# Reconstructing the phylogeographic history of *Coffea*: insights from ancestral area and habitat reconstruction

**DOI:** 10.64898/2026.12.09.772607

**Authors:** An-Sofie Tas, Sander de Backer, Yves Bawin, Arne Mertens, Jonas Depecker, Romain Guyot, Piet Stoffelen, Olivier Honnay, Filip Vandelook, Steven B. Janssens

## Abstract

The genus *Coffea* comprises economically important species across Africa, Madagascar, Asia and Oceania, yet its evolutionary history remains largely unresolved. Here, we present the most species-rich phylogeographic reconstruction of *Coffea* to date, by integrating multilocus data from genotyping-by-sequencing and whole genome sequencing DNA libraries. We combined phylogenetic inference with divergence-time estimation, and diversification analyses, and reconstructed ancestral areas and habitats to infer the geographic and ecological origin of the genus. Our results support a middle Miocene origin of *Coffea* in Africa, with early diversification primarily occurring in the humid evergreen forests of Lower Guinea, which presumably acted as rainforest refugia during Miocene aridification. Climatic fluctuations and tectonic activity likely further influenced the geographic structure of the continental African lineages, while long-distance dispersal events shaped the expansion of the genus into Asia and the West Indian Ocean Islands. Within Madagascar, our analyses indicate a western dry deciduous forest as ancestral area for the Malagasy species, whereafter the clade split in two lineages: one restricted to the drier western forest and the other expanding into the more humid eastern forests. Diversification-rate analyses consistently support a homogeneous diversification process, with no evidence for shifts associated with major climatic or biogeographic events. Overall, this study provides the most complete reconstruction of *Coffea* phylogeography to date, offering an improved framework to understand the evolutionary history of the genus.

## 1. Introduction

Tropical Africa contains some of the world’s richest centers of biodiversity and high concentrations of endemic lineages, underscoring its global importance for biodiversity conservation (Kier et al., 2005; Linder et al., 2012). These centers of rich floristic diversity include the forests of Cameroon and Gabon, the Albertine Rift, the Eastern Arc Mountains, and Madagascar (Linder, 2001, Sosef et al., 2017). The latter is characterized by an exceptionally high species richness and a high degree of endemism (Buerki et al., 2013; Antonelli et al., 2022). However, large areas of tropical Africa remain significantly under sampled compared to other tropical regions, emphasizing the necessity for enhanced sampling efforts and continued botanical exploration (Sosef et al., 2017; Sabatini et al., 2021).

Biodiversity hotspots, which are typically characterized by a high degree of endemism, reflect Africa’s long history of tectonic activity and climate fluctuation, resulting in extensive habitat fragmentation and expansion (White, 1993; Linder, 2001; Couvreur et al., 2021). The formation of the East African Rift System and repeated expansions and contractions of the Guineo-Congolian forests since the middle Miocene caused the fragmentation of habitats into refugia, in turn promoting allopatric speciation (Couvreur et al., 2008; Hamon et al., 2013; Hardy et al., 2013; Dagallier et al., 2020). Subsequent alternations between wet and dry phases during the Miocene-Pliocene further restructured forest cover, strongly influencing patterns of lineages persistence and diversification that underpin present-day tropical African flora (Couvreur et al., 2021; Dagallier et al., 2024). High levels of endemism are even more pronounced in Madagascar, where biogeographic distinctiveness is rooted not only in its long isolation from mainland Africa for 80 -90 million years but also in its complex topography (Storey et al., 1995; Vences et al., 2009). Tectonic uplift of the Central Highlands created a steep eastern slope, generating pronounced environmental gradients, promoting local adaptation and shaping patterns of plant diversification (Vences et al., 2009; Buerki et al., 2013; Clementucci et al., 2025).

Despite its rich biodiversity and distinct biogeographical context, many African plant lineages remain poorly studied, and the evolutionary histories of most taxa are still largely unresolved. One such lineage is the genus *Coffea* (Rubiaceae) that, with the inclusion of the formerly distinct genus *Psilanthus,* currently counts 133 species (Davis et al., 2011; Davis & Rakotonasolo, 2021; Stoffelen et al., 2021; WCVP, 2025). *Coffea* species occur across tropical Africa, Madagascar, the Comores, the Mascarene islands, South and Southeast Asia, and Oceania, with diversity hotspots in Cameroon, Tanzania, and Madagascar (Davis et al., 2006; Razafinarivo et al., 2012). Most species are understory shrubs of humid evergreen forests, although several *Coffea* taxa also occur in dry deciduous forests, shrublands or savanna mosaics, reflecting the genus’ broad ecological range and consequent morphological variability (Davis et al., 2006, 2011; Bezandry et al., 2023; Hendrickx et al., 2024). Beyond its ecological significance, *Coffea* includes two globally important crop species, *C. arabica* and *C. canephora*, which underpin a multibillion dollar industry and sustain millions of smallholder livelihoods (International Trade Centre, 2021). The genus also contains several lesser-known species with economic potential, broadening the scope for future crop development and diversification (Davis et al., 2020; 2021; 2022.; Tas et al. 2025).

Advances in phylogenetics have substantially improved our understanding of the relationships within *Coffea* (Davis et al., 2011; Hamon et al., 2017; Guyeux et al., 2019; Bawin et al., 2021; Bezandry et al., 2024). Molecular evidence consistently supports the existence of two major clades: (i) the less diverse XC group (xeno-coffee) compromising 21 described species, *C. rhamnifolia*, *C. neoleroyi*, and former *Psilanthus* species, distributed across Africa, Asia, and Oceania; and (ii) the more species rich EC group (eu-coffee), which includes the remaining 112 *Coffea* species, restricted to continental Africa, Madagascar, the Mascarene islands and the Comores (Hamon et al., 2017; Guyeux et al., 2019). Current phylogenetic evidence suggests an ‘Out-of-Africa’ scenario, with early diversification occurring on the continent, followed by at least two independent eastward dispersal events to Asia and the Western Indian Oceans Islands (WIOI) during the Miocene (Maurin et al., 2007; Davis et al., 2011; Kainulainen et al., 2017). In other pantropical lineages, an analogous trend of diversification on continental Africa and dispersal to Asia and the WIOI also occurred during the Miocene, either through long-distance dispersal events or, through migration across Arabia and Central Asia (Zhou et al., 2012; Couvreur et al., 2015; Malcomber, 2002). However, current biogeographical reconstructions of *Coffea* remain partly inconclusive, whereby the possibility of an Asian origin cannot be ruled out (Hamon et al., 2017; Kainulainen et al., 2017). Nevertheless, recent molecular phylogenetic data provide a robust framework for more detailed assessments into the evolutionary history and dispersal patterns of the genus (Hamon et al., 2017; Bawin et al., 2021).

To understand biogeographical patterns, it is essential to consider species´ dispersal capacities and reproductive biology. Seed dispersal in *Coffea* is primarily endozoochorous, mediated by frugivorous birds and mammals, including bats, primates, and lemurs (Oryem-Origa, 2003; Anthony et al. 2010). These vectors enable local seed dispersal but are less likely to account for long-distance dispersal. Nevertheless, occasional long-distance dispersal events must have been essential for colonizing Madagascar, the Comores, the Mascarene islands and Asia, exemplified by the species of Mauritius which originated from a single synchronous dispersal event from Madagascar or possibly mainland Africa (Nowak et al., 2014). The recalcitrant nature of *Coffea* seeds, characterized by high sensitivity to desiccation (Baschenis et al., 2025), constrains post-dispersal survival and establishment, thereby contributing to the geographical structuring of the genus. Beyond seed dispersal, reproductive mechanisms may have shaped the distribution of *Coffea* lineages. Most *Coffea* species are self-incompatible, which constrains the establishment on remote islands (Baker, 1967; Grossenbacher et al., 2017). Yet notable known exceptions on self-incompatibility include the African species *C. arabica*, *C. anthonyi,* and *C. heterocalyx* (Coulibaly et al., 2002; Stoffelen et al., 2009). Data on reproductive systems for the former *Psilanthus* species are limited, though *C. bengalensis* is known to be self-fertile (Noirot et al., 2015). The successful establishment of the Malagasy *Coffea* species, despite their self-incompatibility, raises questions about the mechanisms that enabled their colonization (Nowak et al., 2011).

Despite growing genomic resources and improved phylogenetic analyses, key aspects of *Coffea*’s evolutionary history remain unresolved. In particular, the ancestral origin of the genus, the timing and direction of major dispersal events, habitat transitions, and patterns of diversification through time are still unclear. This study combines phylogenetics with age estimation and biogeographical analyses to provide a comprehensive assessment of the evolutionary history of the genus. Leveraging the most complete species sampling available, we perform the first diversification analyses and ancestral habitat construction for *Coffea*, alongside the most detailed ancestral area reconstruction to date. Specifically, in this study, we aim to: 1) infer the ancestral origin of the genus *Coffea*; 2) clarify the direction and timing of major dispersal events; 3) characterize habitat shifts across the genus; and to 4) examine diversification dynamics in relation to past climatic and geological events.

## 2. Materials & Methods

### 2.1. Sampling and data processing

Genotyping-by-sequencing (GBS) data from DNA libraries prepared with the restriction enzyme PstI and whole genome sequencing (WGS) data of 80 *Coffea* species (including seven former *Psilanthus* species) were retrieved from Hamon et al. (2017) and Bawin et al. (2021) for the *Coffea* phylogenetic analyses. The outgroup consisted of four species from the Coffeeae tribe and one from the closely related Bertiereae tribe. Details of all samples and associated metadata are provided in Table A1.

To align the 150 base pairs (bp) paired-end data from Bawin et al. (2021) with the 100 bp single-end data from Hamon et al. (2017), only forwards reads from the former were used and 3’-trimmed. Afterwards, the read data from Hamon et al. (2017) were demultiplexed with an error rate of 0.1. Read length variation after demultiplexing due to differences in internal barcode lengths was removed to obtain reads of 91 bp long in all samples. Next, 3’ adapters and 5’ and 3’ restriction site remnants were removed in all samples from both datasets with an error rate of 0.1 and a minimum read length after trimming of 20 bp. All these steps were conducted with Cutadapt v3.5 (Martin, 2011), if possible via GBprocesS v4 (Schaumont et al., 2020). Reads with more than 5 ambiguous nucleotide calls (N’s), an average quality score below 25, or intact PstI restriction sites were discarded with GBprocesS.

### 2.2. Read processing

Cleaned read sets were mapped to the *Coffea canephora* reference genome sequence (Denoeud et al., 2014), which was the only available genome sequence of this species at the time of the analysis, using the BWA-MEM algorithm in BWA v0.7.17 (Li, 2013). Mapped reads were indexed and sorted, and reads with a mapping quality (MAPQ) score below 20 were removed with Samtools v1.17 (Li et al., 2009). Read groups were attached to each read using the AddOrReplaceReadGroups tool from Picard (Broad Institute, 2019). Single Nucleotide Polymorphisms (SNPs) were subsequently called in the GBS samples using the UnifiedGenotyper from the Genome Analysis ToolKit (GATK) v3.7 (McKenna et al., 2010). The HaplotypeCaller from GATK v4.2 (Poplin et al., 2017) was used for SNP calling in the WGS samples. SNP calls were filtered for a minimum SNP quality score of 20 and a minimum genotype quality score of 20 with vcftools v0.1.17 (Danecek et al., 2011). Only polymorphic and bi-allelic SNP calls were retained using GATK. SNP calls were additionally filtered for a minimum allele depth of 3, a minimum total depth of 20, and a data completeness of 5% with a custom python script.

### 2.3. Phylogenetic analysis and molecular dating

The start and end positions of the GBS loci on the *C. canephora* reference genome (Denoeud et al., 2014) were determined with SMAP *delineate* (Schaumont et al., 2022). Loci were filtered to have a minimum stack depth of 5, a minimum cluster depth of 10 and a minimum data completeness of 5% of the samples. SNPs from both GBS and WGS samples were integrated in consensus sequence alignments for each locus using the SMAPapp-Alignment.py script in the SMAPapps GitLab project (https://gitlab.com/ybawin/smapapps). Consensus sequences were constructed with alleles supported by a minimum of five reads and a minimum frequency of 20% in the locus, and included both SNPs and invariable sites. Only sequences with less than 25% missing nucleotide calls compared to the total locus length or without any unambiguous nucleotide calls on SNP positions were retained.

Maximum likelihood locus trees were reconstructed with IQ-TREE v3.0.1 (Wong et al., 2025). The best-fitting substitution model per locus was selected based on the corrected Akaike Information Criterion (AICc) value using the ModelFinder tool (Kalyaanamoorthy et al., 2017). Local posterior probability values for branch support were calculated based on 1000 non-parametric bootstrap replicates. All locus trees were combined into one final species tree with ASTRAL-III (Zhang et al., 2018). Outgroups were removed from the phylogeny using the R package *ape* (Paradis and Schliep, 2019) prior to molecular dating.

Divergence times were estimated in BEAST v1.10.4 (Suchard et al., 2018). A node calibration was applied to the root of the *Coffeeae* tribe (normal distribution, µ = 27.3 Ma, σ =1) based on the results from Bremer & Eriksson (2009). The substitution model was GTR+G+I and Yule process was chosen as tree prior. A lognormal uncorrelated relaxed molecular clock model (Drummond et al., 2006) was applied to account for rate variation among lineages. Three MCMC chains were run for 100 million generations, sampling every 1000 generations. Convergence was assessed using Tracer v1.7.1 (Rambaut et al., 2018), ensuring that all ESS values exceeded the threshold of 200. After discarding the initial 10% as burn-in, the maximum clade credibility tree was generated using TreeAnnotator v1.10.4 (Suchard et al., 2018), with median node heights and 95% HPD intervals reported. The time-calibrated tree was visualised and annotated using FigTree v1.4.5 (Rambaut, 2018).

### 2.4. Diversification analyses

To investigate significant shifts in diversification rates across the history of *Coffea*, we employed Bayesian Analysis of Macroevolutionary Mixtures (BAMM v2.5.0; Rabosky, 2014), which utilises a reversible-jump MCMC framework to explore a wide range of diversification models. Priors were set with BAMMtools (Rabosky et al., 2014) and analyses were conducted with 10 million generations, sampling every 1000 generations. Convergence was assessed using effective sample sizes (ESS > 200) after discarding the first 10% as burn-in. During post-analysis and visualization using BAMMtools we identified the most probable shift configurations and visualised rate heterogeneity across the phylogeny. Because BAMM allows for heterogeneous sampling among clades, we specified clade-specific sampling proportions estimated from available Coffea phylogenies (Anthony et al., 2010; Bezandry et al., 2024; Davis et al., 2011; Hamon et al., 2017; Maurin et al., 2007; Razafinarivo et al., 2013; Tas et al., 2025); these values are reported in Table A2. In addition, we also estimated clade-specific diversification rates for four focal groups: the former *Psilanthus* species, the AFR-subclade, the WIOI-subclade, and the Malagasy species (including *C. humblotiana*).

Taking into account the critique for BAMM (Moore et al., 2016), the R packages TESS v2.1.2 (Höhna, 2013) and MEDUSA (Alfaro et al., 2009) were also used. TESS estimated the time-dependent speciation and extinction rates under a Bayesian framework, with 100 million iterations, a 10% burn-in and, assuming a total of 133 species in the *Coffea* genus, a sampling fraction of 0.60. MEDUSA applied a stepwise AIC approach to detect significant shifts in diversification across the tree, comparing models of varying complexity to determine the most parsimonious explanation for the observed diversity patterns (Alfaro et al., 2009). The results from the BAMM, TESS, and MEDUSA analyses were compared to assess the robustness of inferred diversification shifts. All analyses were carried out in R v.4.5.1 (R Core Team, 2025).

### 2.5. Ancestral Area Reconstruction

The ancestral area reconstruction was carried out using the R package BioGeoBEARS (V1.1.1; Matzke, 2013) and the ultrametric tree obtained from the BEAST analysis. To delineate the distribution area of each species, we compiled occurrence records from herbarium samples retrieved from GBIF (GBIF.org, 2026), RAINBIO (Dauby et al., 2016) and the BR herbarium (BR; Meise Botanic Garden, 2024). The resulting dataset was cleaned to remove erroneous records and duplicate occurrences. An overview of the number of occurrences available per species is provided in Table A3. Species presence or absence was coded across 16 predefined geographical regions based on the distributions of extant *Coffea* species. The regions were defined using the terrestrial ecoregions of Olson et al. (2001) as a guiding framework, together with the bioregions proposed by Droissart et al. (2018) and were selected to encompass well-established centers of plant endemism and vegetation differentiation across tropical Africa (White, 1979; White, 1993; Linder, 2001; Linder et al., 2012; Moat & Smith, 2007). This resulted in the following regions (Fig. 1): (A) Upper Guinea; (B) Lower Guinea; (C) Congo basin; (D) Angola; (E) Albertine rift; (F) Eastern African rift; (G) East African coastal; (H) Ethiopian highlands; (I) Somalia; (J) Comoros; (K): Arid Madagascar; (L) Dry deciduous Madagascar; (M) Subhumid Madagascar; (N) Humid Madagascar; (O) Mascarenes; (P) Asia.

**Fig. 1.**
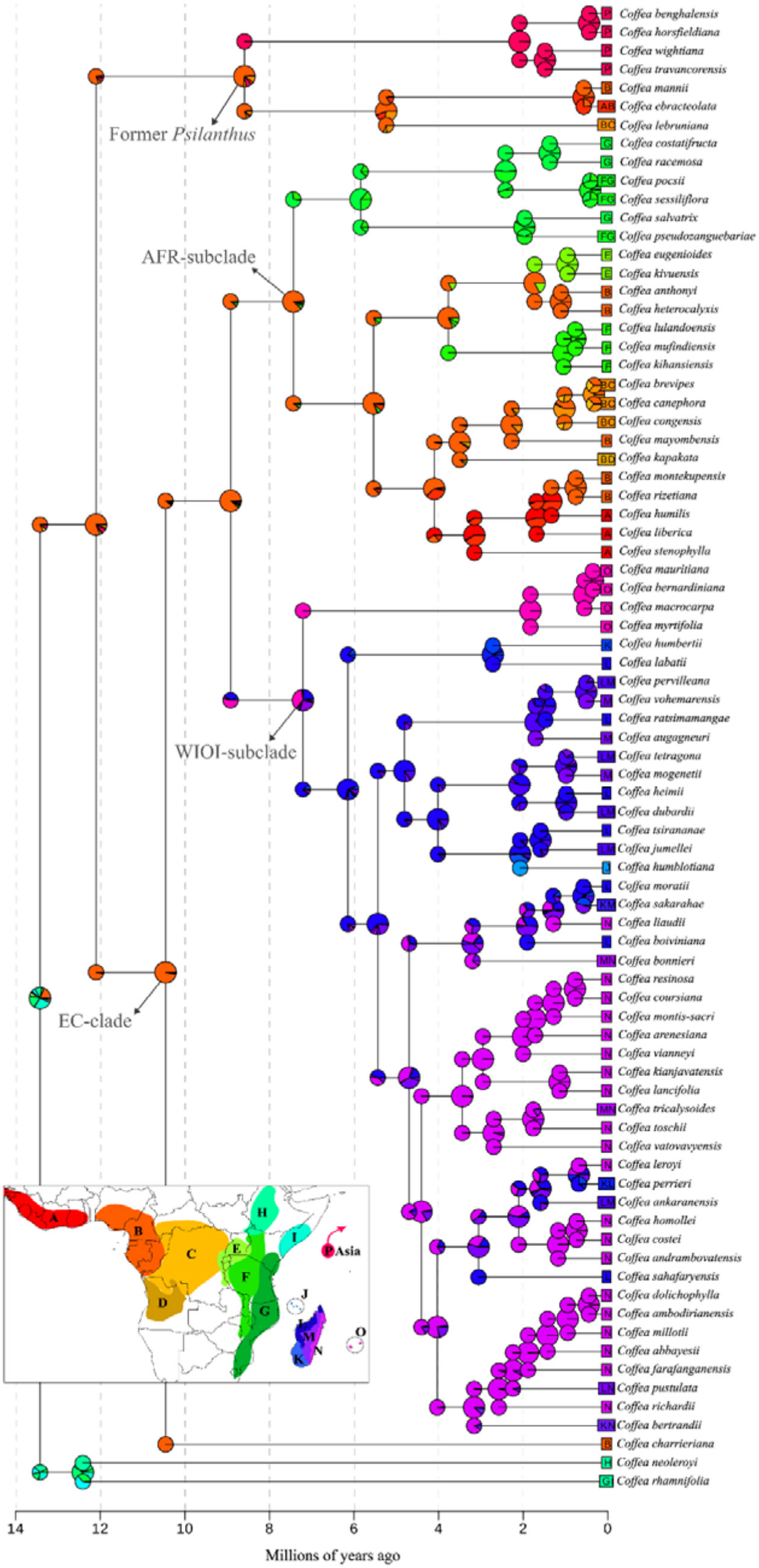
Ancestral range reconstruction in Coffea inferred under the DEC+J model using BioGeoBEARS. Pie charts represent relative frequencies of ancestral regions, corresponding to: (A) Upper Guinea; (B) Lower Guinea; (C) Congo basin; (D) Angola; (E) Albertine rift; (F) Eastern African rift; (G) East African coastal; (H) Ethiopian highlands; (I) Somalia; (J) Comoros; (K): Arid Madagascar; (L) Dry deciduous Madagascar; (M) Subhumid Madagascar; (N) Humid Madagascar; (O) Mascarene islands; (P) Asia.

To conduct the BioGeoBEARS analysis, the maximum number of ancestral areas at each node was set to two, as this represents the maximum distribution range for most of the *Coffea* species. Biologically implausible range combinations were excluded from the analyses using an allowed area combination matrix (Table A.4). Dispersal rates among areas were parameterized in function of the distance between the areas and existing ocean barriers (Table A.5). In addition, we calculated a distance matrix based on minimum boundary-to-boundary distances between areas, which was incorporated into the analyses as an objective measure of geographic separation (Table A.6). Three different models were applied: DIVA (dispersal-vicariance analysis; Ronquist, 1997), DEC (dispersal-extinction-cladogenesis; Ree & Smith, 2008), and BayArea-like (BAYAREALIKE; Landis et al., 2013). We tested the models with and without founder-event speciation, which is incorporated with the *j* parameter and allows range switching at cladogenesis in which one daughter lineage occupies a new range while the other retains the ancestral range (Matzke, 2014). Model performance was compared using AIC (Akaike, 1974) and Akaike weights (AICwt) (Burnham and Anderson, 2002).

### 2.6. Ancestral Habitat Reconstruction

We examined ecological niche evolution by testing habitat shifts across the phylogeny. Habitat was classified into three broad categories based on the literature (Table A.7): ‘humid evergreen rainforests’, ‘seasonally dry forests’ (including transition forests and dry deciduous forests) and ‘shrubland and savannah vegetation’. Ancestral states of habitat type were reconstructed using *simmap* (stochastic character mapping; Revell, 2012) as implemented in the R package *phytools 2.0*. We applied an equal-rates (ER) model, which assumes that all possible transitions between states occur at the same rate, to limit overfitting given the size of the dataset and performed 5,000 simulations. For comparison, Maximum Likelihood reconstruction was also conducted in Mesquite v. 4.02 (Maddison and Maddison, 2025), using the k-state one parameter Markov model (Mk1), which assumes equal transition probabilities among all habitat states.

## 3. Results

### 3.1. Phylogenetic analysis and molecular dating

Phylogenetic analyses were based on Single Nucleotide Polymorphisms (SNPs) datasets derived from both whole genome sequencing (WGS) and genotyping-by-sequencing (GBS). Loci were defined using the GBS data, which yielded 56,935 high-quality SNPs across 13,583 unique loci, spanning 1.14 Mbp (0.23%) of the 570-Mbp *Coffea canephora* reference genome (Denoeud et al., 2014). After filtering, 8,029 polymorphic loci were retained for phylogenetic analyses. WGS-derived SNPs were subsequently extracted from these same loci, allowing the GBS and WGS datasets to be combined for phylogenetic reconstruction. Inference with ASTRAL-III recovered a consensus species tree congruent with previous studies (Hamon et al., 2017; Bawin et al., 2021). Overall, clades were well supported by their local posterior probabilities (LPP) values (LPP > 0.95) for most nodes. Some species-level relationships, particularly within the West Indian Ocean Islands (WIOI) subclade and the node separating former *Psilanthus* species from the EC clade, were less strongly supported (LPP < 0.95; Fig. A1).

Bayesian molecular dating analyses suggest a middle Miocene origin for *Coffea*, with the genus emerging around 13.4 Ma (23.4 -10.0 Ma 95% HDP). Divergence between the Asian and African lineages formerly assigned to *Psilanthus* is estimated at 8.6 Ma (4.3 -13.3 Ma 95% HDP). The African mainland subclade (AFR) has an estimated crown age of 7.4 Ma (4.3 - 10.8 Ma 95% HDP). Dispersal of *Coffea* species to the WIOI occurred at approximately 7.2 Ma (4.2 - 10.4 Ma % HDP). An overview of node age estimates across the phylogeny is presented in Fig. A2.

### 3.2. Diversification analysis

The three methods employed in this study did not identify significant variations in speciation and extinction rates across the *Coffea* genus. BAMM analyses explored models with multiple diversification-rate regimes. Posterior support across these analyses was strongest for configurations without diversification-rate shifts, supporting a constant rate model of *Coffea* diversification. Visualization of speciation and extinction rates across the phylogeny revealed relatively homogeneous dynamics through time and among lineages (Fig. A3). Effective sample sizes for all parameters exceeded 200, indicating adequate MCMC convergence. In addition, clade-specific evolutionary rates were determined for four groups: the former *Psilanthus* species, the AFR-subclade, the WIOI-subclade and the Malagasy species (including *C. humblotiana*). For all four groups, speciation rates through time analyses supported a constant rate diversification model (Fig. A4). Similarly, TESS analyses provided no evidence for significant shifts in diversification rates. Estimated speciation and extinction rates varied smoothly through time, with credibility intervals overlapping across the temporal span of the phylogeny (Fig. A5). MEDUSA analyses identified a single branch with maximal shift frequency (1.00), however, there was no support for additional diversification-rate shifts (Fig. A6). Across all analyses, results indicate that *Coffea* diversification shows no evidence of discrete lineage-specific rate shifts and hence, is characterized by relatively homogeneous diversification dynamics through time.

### 3.3. Ancestral area reconstruction

The ancestral area reconstruction performed in BioGeoBEARS identified the DEC+J model as the best-fitting model for our time-calibrated phylogeny. Under this model, range evolution is inferred through dispersal, local extinction, and cladogenetic range subdivision, while additionally allowing founder-event (jump) dispersal at speciation events. The estimated dispersal multiplier parameter (w = 0) indicates that the a priori dispersal multiplier matrix had no effect on inferred dispersal probabilities. Hence, differences in predefined connectivity among regions were not supported by the data. The distance exponent was negative but minor (x = -0.2784), indicating a small decay of dispersal probability with increasing geographical distance. Range evolution was driven by anagenetic dispersal (d = 0.0545) and founder-event speciation (j = 0.0383), while extinction was effectively absent (e = 0).

The reconstruction indicates that the most common ancestor of *Coffea* occurred within Africa, with the Horn of Africa (HI), Eastern Africa (FG) and Lower Guinea (B) receiving similarly high relative frequencies (Fig. 1). The ancestral ranges of the former *Psilanthus* clade, the EC-clade, and the AFR-subclade are strongly supported to be located in Lower Guinea (B), suggesting that this region played a central role in the early diversification of *Coffea*. Within the AFR-subclade, a dispersal event from Lower Guinea (B) to the East African coastal regions (G) is inferred at approximately 7.4 Ma. Later, around 3.8 Ma a dispersal event in the same direction occurred from Lower Guinea (B) into the East African montane region (F).

Within the DEC+J framework, founder-event dispersal (*j*, jump dispersal leading to speciation) from Lower Guinea (B) to Asia (P) is inferred to explain the presence of *Coffea* species in South and Southeast Asia (Fig. 1). Likewise, a founder-event dispersal from mainland Africa is inferred for the colonization of the WIOI. However, the ancestral range of the WIOI-subclade remains unresolved, with the Mascarene Islands (O), Eastern Madagascar (MN), and Western Madagascar (L) all receiving substantial frequencies. The ancestral range of the Malagasy *Coffea*, including the Comorian species *C. humblotiana*, is strongly supported as Western Madagascar (L). Within the Malagasy species, a divergence dated to approximately 5 –4 Ma separates lineages retaining an ancestral range in Western, drier Madagascar (L), from those inferred to occupy eastern, more humid regions (MN and N).

### 3.4. Ancestral Habitat Reconstruction

The stochastic mapping results were consistent with the Maximum Likelihood estimates (Fig. A7). The reconstructions suggest that the most recent common ancestor of *Coffea* most likely occupied humid evergreen forests (Fig. 2). Furthermore, according to the relative time spent in each state, this habitat has been the predominant type (59.9%) throughout the evolutionary history of *Coffea*. Ancestral state reconstructions further suggest that the ancestral nodes corresponding to the former *Psilanthus*-species, the AFR-subclade, and the WIOI-subclade were all associated with humid evergreen forest. Occupation of drier habitats, seasonally dry forest and shrublands and savanna vegetation, appears to have evolved more recently. Across the phylogeny, multiple lineages subsequently colonised these drier environments. Analyses of transition dynamics indicate that the highest expected number of habitat shifts occurred from humid evergreen forest to seasonally dry forest (Table A8).

**Fig. 2.**
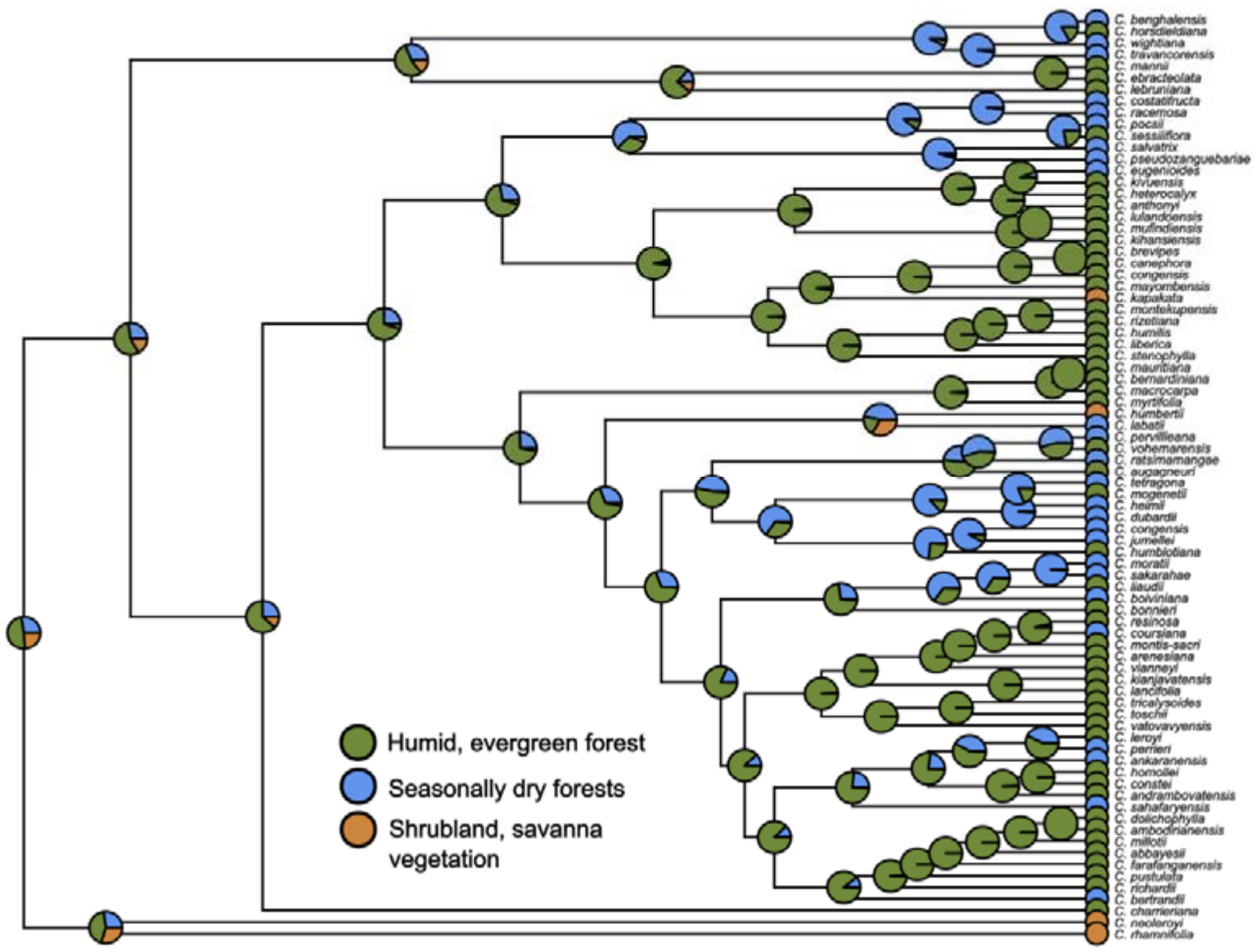
Habitat preference evolution in *Coffea* inferred using stochastic character mapping (*simmap*) under the ER model. Pie charts represent relative frequencies of ancestral habitats, corresponding to Humid, evergreen forest; Seasonally dry forests; Shrubland, savanna vegetation.

## 4. Discussion

The phylogeny inferred here is the most species-rich reconstruction of the economically important genus *Coffea* to date. Molecular dating analyses indicate a middle Miocene origin of the genus, consistent with previous studies (Hamon et al., 2017; Kainulainen et al., 2017; Bawin et al., 2021). While earlier studies suggested an African origin, under an ‘Out-of-Africa’ hypothesis, they could not conclusively exclude an Asian origin (Anthony et al., 2010; Hamon et al., 2017). Our ancestral area reconstruction provides strong support for an African origin for *Coffea*. However, the precise location within the continent remains unresolved, with both west and east Africa emerging as plausible ancestral regions, requiring further investigation.

During the middle Miocene, when the last common ancestor of *Coffea* existed, Africa was very likely characterized by a continuous pan-tropical rainforest belt, connecting east and west Africa (Couvreur et al., 2021; Dagallier et al., 2024). It is therefore plausible that the ancestral *Coffea* lineage had a broad distribution across this belt. Moreover, our stochastic mapping results identified humid evergreen forest as the most likely ancestral habitat, consistent with the hypothesis that ancestral *Coffea* may have occupied these widespread tropical forests.

Climatic changes during the middle-late Miocene (∼11 Ma onwards) led to increasing aridification, promoting the expansion of open habitats and grasslands, and fragmenting the pan-tropical rainforest belt (Couvreur et al., 2021; Dagallier et al., 2024). Our results reveal a corresponding geographical split, with one lineage retaining a distribution in west Africa (Lower Guinea) and the other (represented by *C. rhamnifolia* and *C. neoleroyi*) in east Africa. Between approximately 12 and 8 Ma, diversification occurred predominantly in Lower Guinea, suggesting that this region has played a major role in the early diversification of *Coffea*. This area may have functioned as a rainforest refugium during the middle-late Miocene, providing relatively stable and humid conditions that facilitated sustained diversification (de la Estrella et al., 2020; Dagallier et al., 2024). Our stochastic mapping results further support that the early diversification primarily took place in humid evergreen forests.

Within the AFR-subclade, an additional geographic split took place during the late Miocene separating west and east African lineages. This divergence may be linked to tectonic activity associated with the uplift of the western branch of the East African Rift System (Couvreur et al., 2008). During the Pliocene, the re-expansion of tropical rainforests likely increased connectivity between west and east Africa (Couvreur et al., 2021), a pattern reflected in inferred dispersal events from west to east Africa, illustrated by the clade including *C. lulandoensis*.

Dispersal from mainland Africa to Asia during the Miocene can be explained by two scenarios: a long-distance dispersal event or stepwise migration via the Arabian Peninsula and Central Asia following the closure of the Tethys Sea (Hamon et al., 2013; Thomas et al., 2015). The latter hypothesis is consistent with proposed dispersal routes for primates, a known vector for *Coffea* seed dispersal (Oryem-Origa, 2003), and has been invoked for other plant lineages as well (Malcomber et al., 2002; Fleagle and Gilbert, 2006; Zhou et al., 2012; Schneider et al., 2022). Additionally, the presumed self-compatibility of former *Psilanthus* species may have facilitated the establishment during this eastwards dispersal (Hamon et al., 2017).

Dispersal to the West Indian Ocean Islands (WIOIs) originated from continental Africa, although the exact pathway remains uncertain. A stepping stone scenario via the Mascarene islands prior to colonization of Madagascar cannot be excluded, however, it is biologically implausible. Previous work on coffee by Nowak et al. (2014) using molecular phylogenetics, was also unable to resolve this scenario. Our results, however, confirm that the colonization of the WIOIs resulted from a single long distance dispersal event (Anthony et al., 2010; Hamon et al., 2017; Kainulainen et al., 2017), potentially facilitated by birds or rare rafting events (Thomas et al., 2015; Kainulainen et al., 2017). Moreover, such long-distance dispersal may have been aided by the late Serravalian-Messinian land connections, which were characterized by subaerial exposure, carbonate platforms, and shallow sedimentary systems (Masters et al., 2020).

Within Madagascar, the ancestral range of *Coffea* is inferred to be the western region, characterized by dry deciduous forests, consistent with previous findings (Hamon et al., 2017). During the early Pliocene, the Malagasy clade underwent a geographic split into two subclades: one adapted to the drier western forests and the other to the more humid eastern forests. This divergence may have been driven by increasing aridification on the islands linked to declining Indian Ocean temperatures (de Wit, 2003; Antonelli et al., 2022).

Diversification analyses (BAMM, TESS, and MEDUSA), consistently show no evidence for significant shifts in diversification rates across *Coffea*, instead supporting a constant rate model. This suggests that the evolutionary history of the genus is best explained by a homogeneous diversification process. Contrary to the expectations, neither the Miocene climatic transitions nor the colonization of the WIOIs appear to have triggered detectable shifts in diversification rates (Anthony et al., 2010; Hamon et al., 2017; Dagallier et al., 2024). Although incomplete taxon sampling may limit the detection of rate changes, the consistency across the multiple analytical approaches, combined with the explicit correction for missing taxa, supports this conclusion.

Although our dataset extends previous sampling, taxon coverage remains incomplete, and missing lineages may influence both diversification rates and ancestral area and habitat reconstruction. In addition, some nodes in the phylogeny are weakly supported, introducing uncertainty into subsequent analyses. However, our overall typology is consistent with previous phylogenetic studies, suggesting that these effects are likely limited. Species distribution data used for ancestral area reconstruction may be incomplete, as occurrence records for some taxa are sparse, and may not fully capture the species’ distribution. Finally, ancestral habitat reconstructions should be interpreted with caution, as assigning species to discrete habitat categories simplifies the ecological complexity. Climate shifts may also have influenced genome size evolution and transposable elements, as highlighted by Dupeyron et al. (2026). These findings provide a complementary perspective for interpreting *Coffea* phylogeography linking biogeographical history, ecological differentiation and genome evolution. Nevertheless, despite the limitations our results represent the most complete reconstruction of *Coffea* phylogeography currently achievable, providing new insights and a robust framework for future evolutionary and biogeographic studies.

## 5. Conclusion

Our study provides the most detailed reconstruction of *Coffea* phylogeography to date, supporting a middle Miocene African origin, and early diversification primarily in the humid evergreen forests of Lower Guinea. Climatic shifts and tectonic activity during the Miocene presumably influenced the geographic structure of *Coffea* species on continental Africa, while long-distance dispersal events most likely shaped the genus’ expansion into Asia and the West Indian Ocean islands. Our results indicate a largely homogenous diversification process, with no evidence for major shifts in diversification rates across the genus. Overall, these findings offer a robust framework for interpreting the phylogeography and habitat evolution of *Coffea*, providing the most complete synthesis attainable with existing data. Future work should refine the geographic origin of *Coffea* by expanding taxon sampling and incorporating more extensive distribution records. This will help to more precisely pinpoint the ancestral range and clarify dispersal pathways.

## CRediT authorship contribution statement

Conceptualization: An-Sofie Tas, Sander de Backer, Jonas Depecker, Steven B. Janssens; Data curation: An-Sofie Tas, Sander de Backer, Yves Bawin; Formal analysis: An-Sofie Tas, Sander de Backer; Methodology: An-Sofie Tas, Sander de Backer, Yves Bawin, Arne Mertens, Steven B. Janssens; Visualization: An-Sofie Tas, Sander de Backer, Resources: Steven B. Janssens; Writing original draft: An-Sofie Tas, Sander de Backer, Yves Bawin, Writing review and editing: Arne Mertens, Jonas Depecker, Romain Guyot, Piet Stoffelen, Olivier Honnay, Filip Vandelook, Steven B. Janssens; Validation: Romain Guyot, Piet Stoffelen, Olivier Honnay, Filip Vandelook

## Acknowledgments

This study was funded by the Research Foundation-Flanders, research mandate granted to AT (FWO:1173725N).

## Declaration of generative AI use

This paper was researched and written without the use of AI assistance, except for language refinement purposes.

## Legend to Electronic Supplementary Material

**Table A1** Overview of the samples used to create the phylogenetic consensus tree, proving the sources and their corresponding sample code.

**Table A2** Overview of the incomplete taxon sampling percentages for the different subclades: RAC: group of *C. racemosa*; CAN: group of *C. canephora*; EUG: group of *C.eugenioides*; LIB: group of *C. liberica*; EA: East Africa; P-Afr: Former *Psilanthus* species from Africa; P-Az: Former *Psilanthus* species from Asia; BARA: *Baracoffea*; MAD: Madagascar species excl. *Baracoffea*; MAS: species from the Mascarene islands. The Taxon sampling % represents the completeness of the sampling per subclade.

**Table A3** Overview of the number of occurrences available for each species, to calculate the presence-absence matrix among the regions.

**Table A4** Allowed area combination matrix used in the BioGeoBEARS analyses among the regions ((A) Upper Guinea; (B) Lower Guinea; (C) Congo basin; (D) Angola; (E) Albertine rift; (F) East African rift montane; (G) East African coastal; (H) Ethiopian highlands; (I) Somalia; (J) Comoros; (K): Arid Madagascar; (L) Dry deciduous Madagascar; (M) Subhumid Madagascar; (N) Humid Madagascar; (O) Mascarene islands; (P) Asia.).

**Table A5** Multiple dispersal matrix used in BioGeoBEARS analyses to model differential dispersal likelihoods among regions ((A) Upper Guinea; (B) Lower Guinea; (C) Congo basin; (D) Angola; (E) Albertine rift; (F) East African rift montane; (G) East African coastal; (H) Ethiopian highlands; (I) Somalia; (J) Comoros; (K): Arid Madagascar; (L) Dry deciduous Madagascar; (M) Subhumid Madagascar; (N) Humid Madagascar; (O) Mascarene islands; (P) Asia.).

**Table A6** Distance matrix used in BioGeoBEARS analyses based on minimum boundary-to-boundary distance in km between regions ((A) Upper Guinea; (B) Lower Guinea; (C) Congo basin; (D) Angola; (E) Albertine rift; (F) East African rift montane; (G) East African coastal; (H) Ethiopian highlands; (I) Somalia; (J) Comoros; (K): Arid Madagascar; (L) Dry deciduous Madagascar; (M) Subhumid Madagascar; (N) Humid Madagascar; (O) Mascarene islands; (P) Asia.).

**Table A7** overview of the habitat categories, based on the descriptions in the literature.

**Table A8** The expected number of transitions between the three habitats included in the stochastic character mapping (D: Seasonally dry forests; H: Humid evergreen forests; S: Shrubland and savannah vegetation) resulting from 5000 iterations of the equal rates (ER) model with 34.97 changes between habitats on average.

**Fig. A1** Astral-III consensus tree with node support indicated by Local Posterior Probabilities.

**Fig. A2** Divergence times estimates inferred in BEAST using the ASTRAL-III consensus tree.

**Fig. A3** Diversification rate heterogeneity in *Coffea*. The four most credible rate-shifts configurations recovered by BAMM (G1 N1), with a red circle to denote the estimated shift locations.

**Fig. A4** Clade-specific BAMM (N1G1) results showing speciation rates: *Psilanthus* (all former Pislanthus species); AFR (Continental African specific, AFR-subclade); WIOI (Indian Ocean Islands species, WIOI-subclade); Madagascar (Malagasy species and C. humblotiana).

**Fig. A5** TESS speciation and extinction rate estimates.

**Fig. A6** Diversification rate shifts retrieved from MEDUSA.

## Data availability

Data and scripts are available on Zenodo at 10.5281/zenodo.20267904.

## Statements and Declarations

We report no conflict of interest.

