## Appendix A for "Reconstructing the phylogeographic history of *Coffea*: insights from ancestral area and habitat reconstruction"

**Table S1** Overview of the samples used to create the phylogenetic consensus tree, proving the sources and their corresponding sample code.

| Species | origin | Sample code | Sample source | Reference |
| --- | --- | --- | --- | --- |
| *C. abbayesii* | Madagascar | A.601 (K, P, TAN) | KCRS | Hamon et al., 2017 |
| *C. ambodirianensis* | Madagascar | A.572 (K, P, TEF) | KCRS | Hamon et al., 2017 |
| *C. andrambovatensis* | Madagascar | A.310 (K, P, TEF) | KCRS | Hamon et al., 2017 |
| *C. ankaranensis* | Madagascar | A.525 (K, P, TAN) | KCRS | Hamon et al., 2017 |
| *C. anthonyi* | Cameroon | OD72 (K) | BRC | Hamon et al., 2017 |
| *C. arenesiana* | Madagascar | A.403 (K, P) | KCRS | Hamon et al., 2017 |
| *C. augagneuri* | Madagascar | A.966 (TEF) | KCRS | Hamon et al., 2017 |
| *C. benghalensis* | India | BENG (P) | CBI | Hamon et al., 2017 |
| *C. bernardiniana* | Mauritius | MDC (P) | BRC | Hamon et al., 2017 |
| *C. bertrandii* | Madagascar | A.5 (K, P, TAN) | KCRS | Hamon et al., 2017 |
| *C. boiviniana* | Madagascar | A.980 (K, P) | KCRS | Hamon et al., 2017 |
| *C. bonnieri* | Madagascar | A.535 (K, MO, P) | KCRS | Hamon et al., 2017 |
| *C. brevipes* | Cameroon | JA54 (K) | BRC | Hamon et al., 2017 |
| *C. canephora* | CAR | BC53 (K) | BRC | Hamon et al., 2017 |
| *C. charrieriana* | Cameroon | OA22 (BR) | BRC | Hamon et al., 2017 |
| *C. congensis* | Cameroon | CB65 (K) | BRC | Hamon et al., 2017 |
| *C. costatifructa* | Tanzania | OH54 (K) | BRC | Hamon et al., 2017 |
| *C. costei* | Madagascar | A.956 (K, P, TAN, TEF) | KCRS | Hamon et al., 2017 |
| *C. coursiana* | Madagascar | A.570 (K, TAN, TEF) | KCRS | Hamon et al., 2017 |
| *C. dolichophylla* | Madagascar | A.206 (K, P, TEF) | KCRS | Hamon et al., 2017 |

| | | | | |
|---|---|---|---|---|
| *C. dubardii* | Madagascar | A.969 (K, P, TAN) | KCRS | Hamon et al., 2017 |
| *C. ebracteolata* | Ivory coast | PSI11 (K, P) | BRC | Hamon et al., 2017 |
| *C. eugenioides* | Kenya | DA75 (D) | BRC | Hamon et al., 2017 |
| *C. farafanganensis* | Madagascar | A.208 (P, TEF) | KCRS | Hamon et al., 2017 |
| *C. heimii* | Madagascar | A.516 (K, TEF) | KCRS | Hamon et al., 2017 |
| *C. heterocalyx* | Cameroon | JC 62 (K) | BRC | Hamon et al., 2017 |
| *C. homollei* | Madagascar | A.945 (K, P, TEF) | KCRS | Hamon et al., 2017 |
| *C. horsfieldiana* | Indonesia | HOR (K) | ICCRI | Hamon et al., 2017 |
| *C. humbertii* | Madagascar | RNF 785 (P, TEF) | K | Hamon et al., 2017 |
| *C. humblotiana* | Comoros islands | BM 19/20 (K, MO, P, TAN) | BRC | Hamon et al., 2017 |
| *C. humilis* | Ivory coast | G57 (K) | BRC | Hamon et al., 2017 |
| *C. jumellei* | Madagascar | A.974 (P) | KCRS | Hamon et al., 2017 |
| *C. kapakata* | Angola | OK (BR, BM) | BRC | Hamon et al., 2017 |
| *C kianjavatensis* | Madagascar | A.602 (K, P, TEF) | KCRS | Hamon et al., 2017 |
| *C. kihansiensis* | Tanzania | APD 2922 (K, MO) | K | Hamon et al., 2017 |
| *C. kivuensis* | DR Congo | Masumbuko, 749 / BR0000019452418 | | Bawin et al., 2021 |
| *C. labatii* | Madagascar | APD 3096 (K, P) | K | Hamon et al., 2017 |
| *C. lancifolia* | Madagascar | A.320 (K, P, TEF) | KCRS | Hamon et al., 2017 |
| *C. lebruniana* | Gabon | BR0000019881898 | BR | Bawin et al., 2021 |
| *C. leroyi* | Madagascar | A.315 (K, MO, P, TAN) | KCRS | Hamon et al., 2017 |
| *C. liaudii* | Madagascar | A.1013 (K, P) | KCRS | Hamon et al., 2017 |
| *C. liberica* | Ivory Coast | EA64 (K) | KCRS | Hamon et al., 2017 |
| *C. lulandoensis* | Tanzania | APD 2919 (BR, NHT, P) | K | Hamon et al., 2017 |
| *C. macrocarpa* | Mauritius | BM 6/2 (P, K) | BRC | Hamon et al., 2017 |

| | | | | |
|---|---|---|---|---|
| *C. mannii* | Ghana | LC19770367 | BR | Bawin et al., 2021 |
| *C. mauritiana* | Mauritius | BM 17/25 (P, K) | BRC | Hamon et al., 2017 |
| *C. mayombensis* | Cameroon | OI60 | BRC | Hamon et al., 2017 |
| *C. millotii* | Madagascar | A.222 (K, P, TEF) | KCRS | Hamon et al., 2017 |
| *C. mogenetii* | Madagascar | A.975 (P) | KCRS | Hamon et al., 2017 |
| *C. montekupensis* | Cameroon | OM 11 ( BR, K, P, YA) | BR | Hamon et al., 2017 |
| *C. montis-sacri* | Madagascar | A.321 (K, TAN) | KCRS | Hamon et al., 2017 |
| *C. moratii* | Madagascar | A.740 (K, P, MO, TAN, TEF) | KCRS | Hamon et al., 2017 |
| *C. mufindiensis* | Tanzania | APD 2917 (K) | K | Hamon et al., 2017 |
| *C. myrtifolia* | Mauritius | MBR A9 (P, K) | BRC | Hamon et al., 2017 |
| *C. neoleroyi* | Sudan | APD 6008 (K) | K | Hamon et al., 2017 |
| *C. perrieri* | Madagascar | A.12 (TEF) | KCRS | Hamon et al., 2017 |
| *C. pervilleana* | Madagascar | A.957 (TEF) | KCRS | Hamon et al., 2017 |
| *C. pocsii* | Tanzania | 08170 (K) | BRC | Hamon et al., 2017 |
| *C. pseudozanguebariae* | Kenya | H52 (K) | BRC | Hamon et al., 2017 |
| *C. pustulata* | Madagascar | APD 4548 (K, TEF) | K | Hamon et al., 2017 |
| *C. racemosa* | Mozambique | IB62 (K) | BRC | Hamon et al., 2017 |
| *C. ratsimamangae* | Madagascar | A.528 (P, K, TEF) | KCRS | Hamon et al., 2017 |
| *C. resinosa* | Madagascar | A.8 (TEF) | KCRS | Hamon et al., 2017 |
| *C. rhamnifolia* | Somalia | P04003534 (P) | P | Hamon et al., 2017 |
| *C. richardii* | Madagascar | A.575 (P, TEF) | KCRS | Hamon et al., 2017 |
| *C. rizetiana* | | | BR | Collection BR |
| *C. sahafaryensis* | Madagascar | A.978 (P, K) | KCRS | Hamon et al., 2017 |
| *C. sakarahae* | Madagascar | A.304 (P, TEF) | KCRS | Hamon et al., 2017 |

| | | | | |
|---|---|---|---|---|
| *C. salvatrix* | Tanzania | LA60 (K) | BRC | Hamon et al., 2017 |
| *C. sessiliflora* | Kenya | LC20110359-28 | BR | Bawin et al., 2021 |
| *C. stenophylla* | Ivory Coast | FB55 (K) | BRC | Hamon et al., 2017 |
| *C. tetragona* | Madagascar | A.252 (K, MO, TAN) | KCRS | Hamon et al., 2017 |
| *C. toschii* | Madagascar | A.1000 (K, BR, P, TAN) | KCRS | Hamon et al., 2017 |
| *C. travancorensis* | India | PBT2 (K) | CBI | Hamon et al., 2017 |
| *C. tricalysoides* | Madagascar | APD 4503 (K, P) | K | Hamon et al., 2017 |
| *C. tsirananae* | Madagascar | A.515 (TEF) | KCRS | Hamon et al., 2017 |
| *C. vatovavyensis* | Madagascar | A.830 (K, TAN) | KCRS | Hamon et al., 2017 |
| *C. vianneyi* | Madagascar | A.946 (TEF) | KCRS | Hamon et al., 2017 |
| *C. vohemarensis* | Madagascar | A.977 (K, P, MO, TAN) | KCRS | Hamon et al., 2017 |
| *C. wightiana* | India | PBT3 (K) | CBI | Hamon et al., 2017 |
| Outgroup species | | | | |
| *Agrocoffeopsis eketensis* | Cameroon | APD3031 (K) | K | Hamon et al., 2017 |
| *Belonophora coriacea* | Cameroon | OM32 | K | Hamon et al., 2017 |
| *Bertiera iturensis* | Gabon | 2008-1375-47 | K | Hamon et al., 2017 |
| *Calycosiphonia spathicalyx* | Tanzania | APD 3044 (DSM, K) | K | Hamon et al., 2017 |
| *Tricalysia congesta* | Zambia | 200461442-78 | K | Hamon et al., 2017 |

**Table S2** Overview of the incomplete taxon sampling percentages for the different subclades: RAC: group of *C. racemosa*; CAN: group of *C. canephora*; EUG: group of *C.eugenioides*; LIB: group of *C. liberica*; EA: East Africa; P-Afr: Former *Psilanthus* species from Africa; P-Az: Former *Psilanthus* species from Asia; BARA: *Baracoffea*; MAD: Madagascar species excl. *Baracoffea*; MAS: species from the Mascarene islands. The Taxon sampling % represents the completeness of the sampling per subclade.

| **Subclades** | **species** | **Taxon sampling %** |
|---|---|---|

| | | |
|---|---|---|
| RAC | *C. costatifructa; C. pocsii; C. pseudozanguebariae; C. racemosa; C. salvatrix; C. sessiliflora* | 0.6 |
| CAN | *C. brevipes; C. canephora; C. congensis; C. kapakata; C. mayombensis* | 1 |
| EUG | *C. anthonyi; C. eugenioides; C. heterocalyx; C. kihansiensis; C. kivuensis; C. lulandoensis; C. mufindiensis* | 0.875 |
| LIB | *C. humilis; C. liberica; C. montekupensis*<br>*C. rizetiana; C. stenophylla* | 0.5 |
| charrieriana | *C. charrieriana* | 1 |
| EA | *C. rhamnifolia; C. neoleroyi* | 1 |
| P-Afr | *C. ebracteolate; C. lebruniana; C. mannii* | 0.5 |
| P-As | *C. travancorensis; C. benghalensis; C. horsfieldiana; C. wightiana* | 0.4 |
| BARA | C. humbertii; C. labatii | 0.222 |
| MAD | *C. heimii; C. andrambovatensis; C. abbayesii; C. ambodirianensis; C. ankaranensis; C. arenesiana; C. augagneuri; C. bertrandii; C. boiviniana; C. bonnieri; C. costei; C. coursiana; C. dolichophylla; C. dubardii; C. farafanganensis; C. homollei; C. humblotiana; C. jumellei; C. kianjavatensis; C. lancifolia; C. leroyi; C. liaudii; C. millotii; C. mogenetii; C. montis-sacri; C. moratii; C. perrieri; C. pervilleana; C. pustulata; C. ratsimamangae; C. resinosa; C. richardii; C. sahafaryensis; C. sakarahae; C. tetragona; C. toschii; C. tricalysoides; C. tsirananae; C. vatovavyensis; C. vianneyi; C. vohemarensis* | 0.774 |
| MAS | *C. myrtifolia; C. bernardiniana; C. macrocarpa; C. mauritiana* | 0.8 |

**Table S3** Overview of the number of occurrences available for each species, to calculate the presence-absence matrix among the regions.

| Species | number of occurrences |
|---|---|
| *Coffea abbayesii* | 9 |

| | |
| --- | --- |
| *Coffea ambodirianensis = Coffea millotii* | 34 |
| *Coffea andrambovatensis* | 2 |
| *Coffea ankaranensis* | 10 |
| *Coffea anthonyi* | 8 |
| *Coffea arenesiana* | 7 |
| *Coffea augagneuri* | 1 |
| *Coffea benghalensis* | 13 |
| *Coffea bernardiniana = Coffea macrocarpa* | 1 |
| *Coffea bertrandii* | 7 |
| *Coffea boiviniana* | 40 |
| *Coffea bonnieri* | 10 |
| *Coffea brevipes* | 172 |
| *Coffea canephora* | 1204 |
| *Coffea charrieriana* | 1 |
| *Coffea congensis* | 77 |
| *Coffea costatifructa* | 7 |
| *Coffea costei* | 1 |
| *Coffea coursiana* | 8 |
| *Coffea dolichophylla = Coffea millotii* | 34 |
| *Coffea dubardii* | 31 |
| *Coffea ebracteolata* | 141 |
| *Coffea eugenioides* | 99 |
| *Coffea farafanganensis* | 2 |
| *Coffea heimii* | 19 |
| *Coffea heterocalyx* | 3 |
| *Coffea homollei* | 4 |
| *Coffea horsfieldiana* | 1 |
| *Coffea humbertii* | 34 |
| *Coffea humblotiana* | 12 |
| *Coffea humilis* | 60 |
| *Coffea jumellei* | 6 |
| *Coffea kapakata* | 5 |
| *Coffea kianjavatensis* | 3 |
| *Coffea kihansiensis* | 11 |
| *Coffea kivuensis* | 31 |
| *Coffea labatii* | 4 |
| *Coffea lancifolia* | 1 |
| *Coffea lebruniana* | 75 |
| *Coffea leroyi* | 12 |
| *Coffea liaudii* | 19 |
| *Coffea liberica* | 239 |
| *Coffea lulandoensis* | 16 |

| | |
|---|---|
| *Coffea macrocarpa* | 1 |
| *Coffea mannii* | 408 |
| *Coffea mauritiana* | 98 |
| *Coffea mayombensis* | 179 |
| *Coffea millotii* | 34 |
| *Coffea mogenetii* | 17 |
| *Coffea montekupensis* | 53 |
| *Coffea montis-sacri* | 3 |
| *Coffea moratii* | 12 |
| *Coffea mufindiensis* | 159 |
| *Coffea myrtifolia* | 3 |
| *Coffea neoleroyi* | 4 |
| *Coffea perrieri* | 39 |
| *Coffea pervilleana* | 28 |
| *Coffea pocsii* | 10 |
| *Coffea pseudozanguebariae* | 94 |
| *Coffea pustulata* | 8 |
| *Coffea racemosa* | 40 |
| *Coffea ratsimamangae* | 9 |
| *Coffea resinosa* | 65 |
| *Coffea rhamnifolia* | 28 |
| *Coffea richardii* | 36 |
| *Coffea rizetiana* | 1 |
| *Coffea sahafaryensis* | 2 |
| *Coffea sakarahae* | 16 |
| *Coffea salvatrix* | 6 |
| *Coffea sessiliflora* | 64 |
| *Coffea stenophylla* | 24 |
| *Coffea tetragona* | 13 |
| *Coffea toschii* | 5 |
| *Coffea travancorensis* | 5 |
| *Coffea tricalysoides* | 28 |
| *Coffea tsirananae* | 40 |
| *Coffea vatovavyensis* | 1 |
| *Coffea vianneyi* | 1 |
| *Coffea vohemarensis* | 4 |
| *Coffea wightiana* | 10 |

**Table S4** Allowed area combination matrix used in the BioGeoBEARS analyses among the regions ((A) Upper Guinea; (B) Lower Guinea; (C) Congo basin; (D) Angola; (E) Albertine rift; (F) East African rift montane; (G) East African coastal; (H) Ethiopian highlands; (I) Somalia; (J) Comoros; (K): Arid Madagascar; (L) Dry deciduous Madagascar; (M) Subhumid Madagascar; (N) Humid Madagascar; (O) Mascarene islands; (P) Asia.).

| | A | B | C | D | E | F | G | H | I | J | K | L | M | N | O | P |
|---|---|---|---|---|---|---|---|---|---|---|---|---|---|---|---|---|
| A | 1 | 1 | 0 | 0 | 0 | 0 | 0 | 0 | 0 | 0 | 0 | 0 | 0 | 0 | 0 | 0 |
| B | 1 | 1 | 1 | 1 | 0 | 0 | 0 | 0 | 0 | 0 | 0 | 0 | 0 | 0 | 0 | 0 |
| C | 0 | 1 | 1 | 1 | 1 | 1 | 0 | 1 | 0 | 0 | 0 | 0 | 0 | 0 | 0 | 0 |
| D | 0 | 1 | 1 | 1 | 0 | 0 | 0 | 0 | 0 | 0 | 0 | 0 | 0 | 0 | 0 | 0 |
| E | 0 | 0 | 1 | 0 | 1 | 1 | 1 | 1 | 1 | 0 | 0 | 0 | 0 | 0 | 0 | 0 |
| F | 0 | 0 | 1 | 0 | 1 | 1 | 1 | 1 | 1 | 0 | 0 | 0 | 0 | 0 | 0 | 0 |
| G | 0 | 0 | 0 | 0 | 1 | 1 | 1 | 1 | 1 | 1 | 1 | 1 | 1 | 1 | 0 | 0 |
| H | 0 | 0 | 1 | 0 | 1 | 1 | 1 | 1 | 1 | 0 | 0 | 0 | 0 | 0 | 0 | 1 |
| I | 0 | 0 | 0 | 0 | 0 | 1 | 1 | 1 | 0 | 0 | 0 | 0 | 0 | 0 | 0 | 1 |
| J | 0 | 0 | 0 | 0 | 0 | 0 | 1 | 0 | 0 | 1 | 1 | 1 | 1 | 1 | 0 | 0 |
| K | 0 | 0 | 0 | 0 | 0 | 0 | 1 | 0 | 0 | 1 | 1 | 1 | 1 | 1 | 1 | 0 |
| L | 0 | 0 | 0 | 0 | 0 | 0 | 1 | 0 | 0 | 1 | 1 | 1 | 1 | 1 | 1 | 0 |
| M | 0 | 0 | 0 | 0 | 0 | 0 | 1 | 0 | 0 | 1 | 1 | 1 | 1 | 1 | 1 | 0 |
| N | 0 | 0 | 0 | 0 | 0 | 0 | 1 | 0 | 0 | 1 | 1 | 1 | 1 | 1 | 1 | 0 |
| O | 0 | 0 | 0 | 0 | 0 | 0 | 0 | 0 | 0 | 0 | 1 | 1 | 1 | 1 | 1 | 0 |
| P | 0 | 0 | 0 | 0 | 0 | 0 | 0 | 1 | 1 | 0 | 0 | 0 | 0 | 0 | 0 | 1 |

**Table S5** Multiple dispersal matrix used in BioGeoBEARS analyses to model differential dispersal likelihoods among regions ((A) Upper Guinea; (B) Lower Guinea; (C) Congo basin; (D) Angola; (E) Albertine rift; (F) East African rift montane; (G) East African coastal; (H) Ethiopian highlands; (I) Somalia; (J) Comoros; (K): Arid Madagascar; (L) Dry deciduous Madagascar; (M) Subhumid Madagascar; (N) Humid Madagascar; (O) Mascarene islands; (P) Asia.).

| | A | B | C | D | E | F | G | H | I | J | K | L | M | N | O | P |
|---|---|---|---|---|---|---|---|---|---|---|---|---|---|---|---|---|
| A | 1 | 1 | 0.5 | 0.5 | 0.1 | 0.1 | 0.1 | 0.1 | 0.1 | 0 | 0 | 0 | 0 | 0 | 0 | 0 |
| B | 1 | 1 | 1 | 1 | 0.5 | 0.5 | 0.1 | 0.1 | 0.1 | 0 | 0 | 0 | 0 | 0 | 0 | 0 |
| C | 0.5 | 1 | 1 | 1 | 1 | 1 | 0.5 | 1 | 0.5 | 0 | 0 | 0 | 0 | 0 | 0 | 0 |

| | | | | | | | | | | | | | | | | |
|---|---|---|---|---|---|---|---|---|---|---|---|---|---|---|---|---|
| D | 0.5 | 1 | 1 | 1 | 0.5 | 0.1 | 0.1 | 0.1 | 0.1 | 0 | 0 | 0 | 0 | 0 | 0 | 0 |
| E | 0.1 | 0.5 | 1 | 0.5 | 1 | 1 | 1 | 1 | 0.5 | 0 | 0 | 0 | 0 | 0 | 0 | 0 |
| F | 0.1 | 0.5 | 1 | 0.1 | 1 | 1 | 1 | 1 | 1 | 0.1 | 0.1 | 0.1 | 0.1 | 0.1 | 0.1 | 0.1 |
| G | 0.1 | 0.1 | 0.5 | 0.1 | 1 | 1 | 1 | 1 | 1 | 0.5 | 0.5 | 0.5 | 0.5 | 0.5 | 0.1 | 0.1 |
| H | 0.1 | 0.1 | 1 | 0.1 | 1 | 1 | 1 | 1 | 1 | 0.1 | 0.1 | 0.1 | 0.1 | 0.1 | 0.1 | 0.1 |
| I | 0.1 | 0.1 | 0.5 | 0.1 | 0.5 | 1 | 1 | 1 | 1 | 0.1 | 0.1 | 0.1 | 0.1 | 0.1 | 0.1 | 0.1 |
| J | 0 | 0 | 0 | 0 | 0 | 0.1 | 0.5 | 0.1 | 0.1 | 1 | 0.5 | 0.5 | 0.5 | 0.5 | 0.1 | 0.1 |
| K | 0 | 0 | 0 | 0 | 0 | 0.1 | 0.5 | 0.1 | 0.1 | 0.5 | 1 | 1 | 1 | 1 | 0.5 | 0.1 |
| L | 0 | 0 | 0 | 0 | 0 | 0.1 | 0.5 | 0.1 | 0.1 | 0.5 | 1 | 1 | 1 | 1 | 0.5 | 0.1 |
| M | 0 | 0 | 0 | 0 | 0 | 0.1 | 0.5 | 0.1 | 0.1 | 0.5 | 1 | 1 | 1 | 1 | 0.5 | 0.1 |
| N | 0 | 0 | 0 | 0 | 0 | 0.1 | 0.5 | 0.1 | 0.1 | 0.5 | 1 | 1 | 1 | 1 | 0.5 | 0.1 |
| O | 0 | 0 | 0 | 0 | 0 | 0.1 | 0.1 | 0.1 | 0.1 | 0.1 | 0.5 | 0.5 | 0.5 | 0.5 | 1 | 0.1 |
| P | 0 | 0 | 0 | 0 | 0 | 0.1 | 0.1 | 0.1 | 0.1 | 0.1 | 0.1 | 0.1 | 0.1 | 0.1 | 0.1 | 1 |

**Table S6** Distance matrix used in BioGeoBEARS analyses based on minimum boundary-to-boundary distance in km between regions ((A) Upper Guinea; (B) Lower Guinea; (C) Congo basin; (D) Angola; (E) Albertine rift; (F) East African rift montane; (G) East African coastal; (H) Ethiopian highlands; (I) Somalia; (J) Comoros; (K): Arid Madagascar; (L) Dry deciduous Madagascar; (M) Subhumid Madagascar; (N) Humid Madagascar; (O) Mascarene islands; (P) Asia.).

| | A | B | C | D | E | F | G | H | I | J | K | L | M | N | O | P |
|---|---|---|---|---|---|---|---|---|---|---|---|---|---|---|---|---|
| A | 0 | 190 | 1609 | 1950 | 3121 | 3511 | 4211 | 3657 | 4547 | 5181 | 5683 | 5512 | 5611 | 5757 | 6859 | 8726 |
| B | 190 | 0 | 1 | 1 | 1120 | 1485 | 2196 | 1854 | 2672 | 3132 | 3592 | 3439 | 3532 | 3706 | 4782 | 7406 |
| C | 1609 | 1 | 0 | 1 | 1 | 177 | 874 | 304 | 1144 | 1813 | 2451 | 2200 | 2323 | 2391 | 3543 | 5961 |
| D | 1950 | 1 | 1 | 0 | 823 | 1021 | 1359 | 1925 | 2395 | 2375 | 2601 | 2548 | 2625 | 2908 | 3868 | 7355 |
| E | 3121 | 1120 | 1 | 823 | 0 | 1 | 299 | 137 | 626 | 1487 | 2061 | 1831 | 1945 | 2051 | 3179 | 5508 |
| F | 3511 | 1485 | 177 | 1021 | 1 | 0 | 1 | 1 | 261 | 746 | 1023 | 908 | 986 | 1323 | 2225 | 5163 |
| G | 4211 | 2196 | 874 | 1359 | 299 | 1 | 0 | 432 | 1 | 303 | 639 | 430 | 524 | 794 | 1771 | 4939 |
| H | 3657 | 1854 | 304 | 1925 | 137 | 1 | 432 | 0 | 351 | 1836 | 2791 | 2254 | 2293 | 2310 | 3540 | 4472 |
| I | 4547 | 2672 | 1144 | 2395 | 626 | 261 | 1 | 351 | 0 | 1129 | 2109 | 1493 | 1532 | 1558 | 2782 | 3845 |

| | | | | | | | | | | | | | | | | |
|---|---|---|---|---|---|---|---|---|---|---|---|---|---|---|---|---|
| J | 5181 | 3132 | 1813 | 2375 | 1487 | 746 | 303 | 1836 | 1129 | 0 | 794 | 313 | 317 | 304 | 1501 | 5227 |
| K | 5683 | 3592 | 2451 | 2601 | 2061 | 1023 | 639 | 2791 | 2109 | 794 | 0 | 1 | 1 | 1 | 1009 | 5844 |
| L | 5512 | 3439 | 2200 | 2548 | 1831 | 908 | 439 | 2254 | 1493 | 313 | 1 | 0 | 1 | 3 | 960 | 4820 |
| M | 5611 | 3532 | 2323 | 2625 | 1945 | 986 | 524 | 2293 | 1532 | 317 | 1 | 1 | 0 | 1 | 819 | 4867 |
| N | 5757 | 3706 | 2391 | 2908 | 2051 | 1323 | 794 | 2310 | 1558 | 304 | 1 | 3 | 1 | 0 | 739 | 4893 |
| O | 6859 | 4782 | 3543 | 8683 | 3179 | 2225 | 1771 | 3540 | 2782 | 1501 | 1009 | 960 | 819 | 739 | 0 | 4782 |
| P | 8726 | 7406 | 5961 | 7355 | 5508 | 5163 | 4939 | 4472 | 3845 | 5227 | 5844 | 4820 | 4867 | 4893 | 4782 | 0 |

**Table S7** overview of the habitat categories, based on the descriptions in the literature.

| Habitat type | Descriptions in the literature |
|---|---|
| **Humid evergreen forest** | Humid, evergreen forest |
| | Humid, evergreen forest, including drier open-canopy evergreen forest, and low/dwarf canopy evergreen forest |
| | Humid evergreen forest, either rheophytic (especially on sand banks) or in seasonally/temporarily flooded riparian forest |
| | Humid, evergreen forest, including littoral forest |
| | Subhumid, evergreen forest, including drier low-canopy evergreen forest |
| | Humid, evergreen forest, including dwarf evergreen forest, and ‘high-altitude’ cloud forest |
| **Seasonally dry forest** | Seasonally dry forest, either deciduous or mixed deciduous–evergreen forest, including forest on tsingy (karst type) |
| | Transitional forest (transition between humid, evergreen forest and xerophytic, spiny forest), seasonally dry, containing evergreen and deciduous species |
| | Seasonally dry humid, evergreen forest (Sambirano vegetation) |

| | |
| --- | --- |
| | Seasonally dry, deciduous forest, which may contain xerophytic species (drier) or evergreen species (more humid) |
| **Shrubland and savanna vegetation** | Dry shrubland, often Acacia or Acacia Commiphora shrubland, including areas of vegetation on stabilized dunes |
| | On riverbanks, and in seasonally dry Combretum Terminalia savanna woodland, often amongst boulders. |
| | Seasonally dry deciduous forest, and xerophytic shrubland |

**Table S8** The expected number of transitions between the three habitats included in the stochastic character mapping (D: Seasonally dry forests; H: Humid evergreen forests; S: Shrubland and savannah vegetation) resulting from 5000 iterations of the equal rates (ER) model with 34.97 changes between habitats on average.

| From habitat | To habitat | Expected number of transitions |
| --- | --- | --- |
| D | H | 9.85 |
| D | S | 2.75 |
| H | D | 12.72 |
| H | S | 4.37 |
| S | D | 2.55 |
| S | H | 2.73 |

**Fig. S1** Astral-III consensus tree with node support indicated by Local Posterior Probabilities.

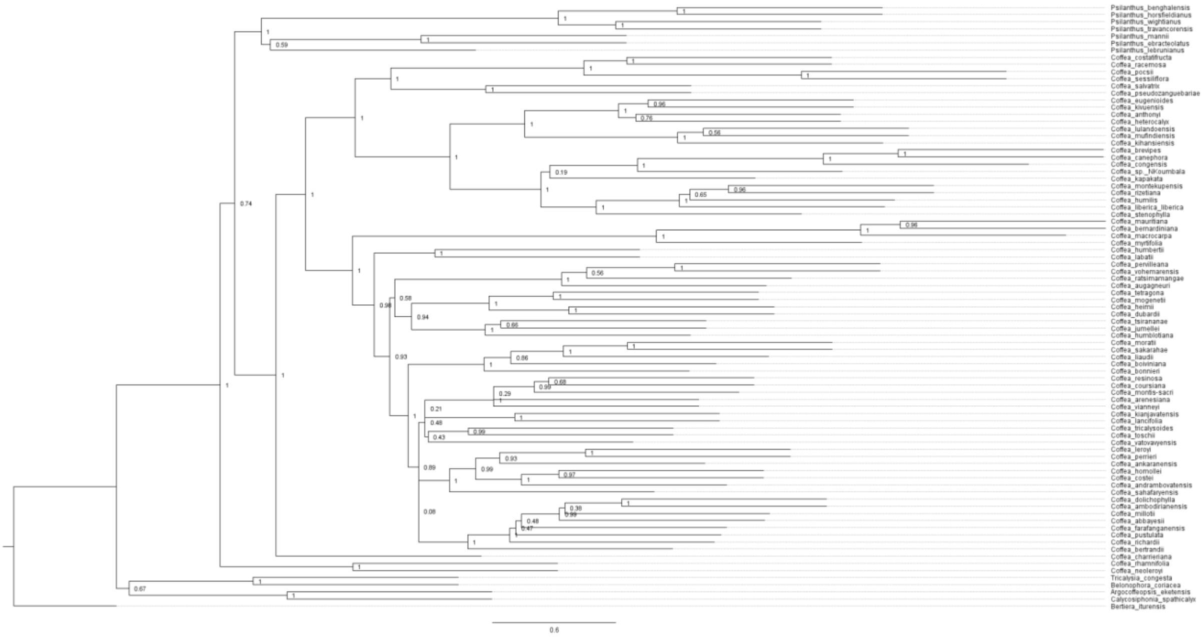


**Fig. S2** Divergence times estimates inferred in BEAST using the ASTRAL-III consensus tree.

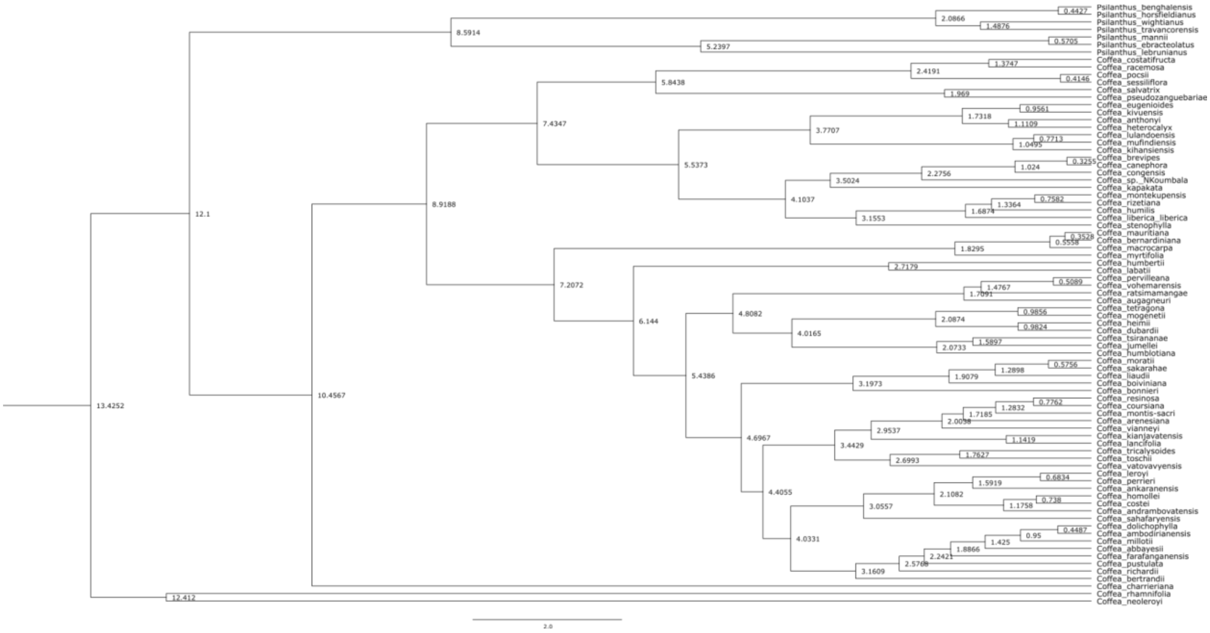

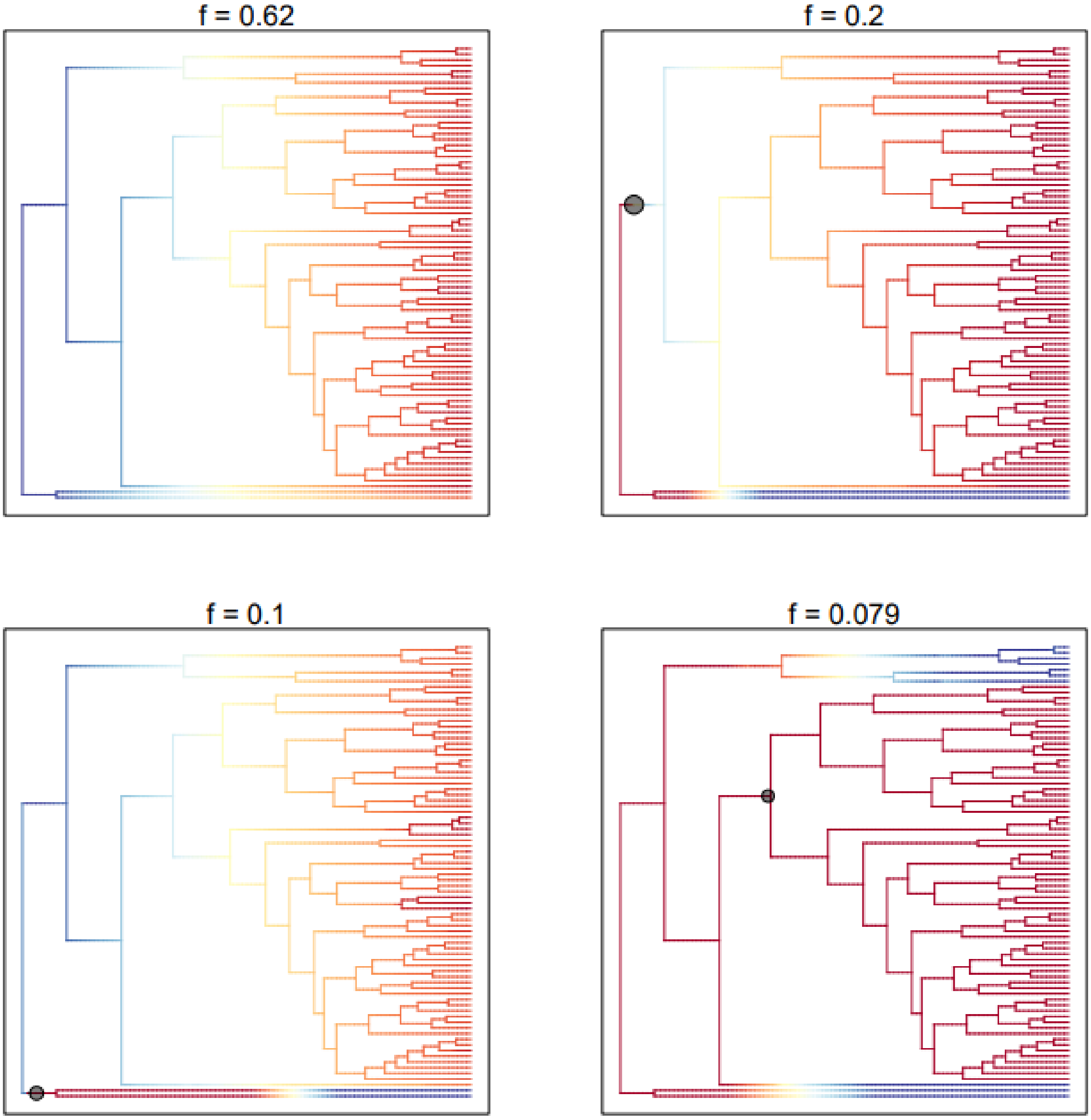


**Fig. S3** Diversification rate heterogeneity in *Coffea*. The four most credible rate-shifts configurations recovered by BAMM (G1 N1), with a red circle to denote the estimated shift locations.

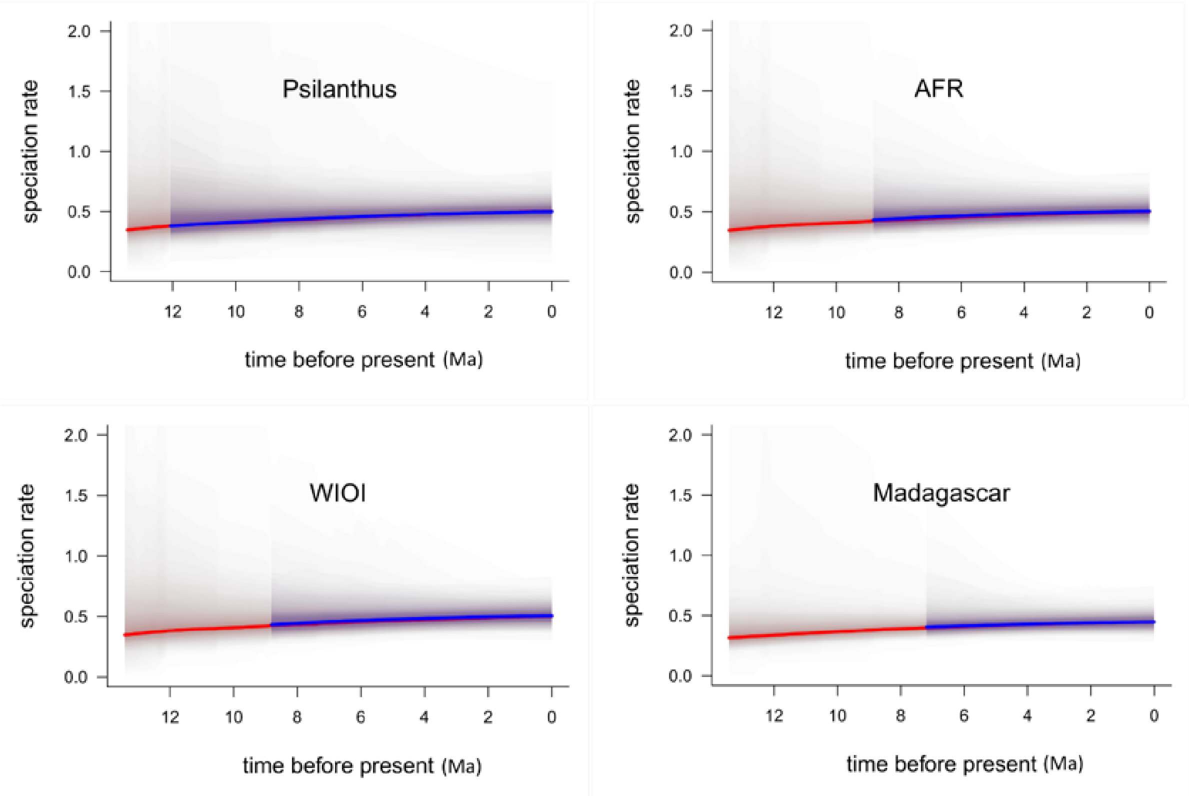


**Fig. S4** Clade-specific BAMM (N1G1) results showing speciation rates: *Psilanthus* (all former Pislanthus species); AFR (Continental African specific, AFR-subclade); WIOI (Indian Ocean Islands species, WIOI-subclade); Madagascar (Malagasy species and *C. humblotiana*).

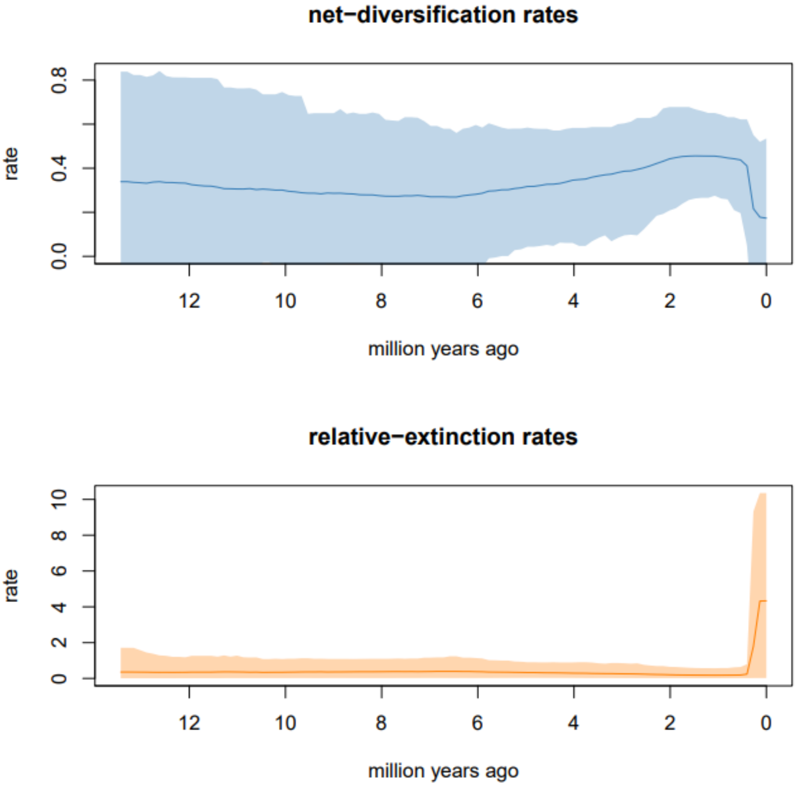


**Fig. S5** TESS speciation and extinction rate estimates.

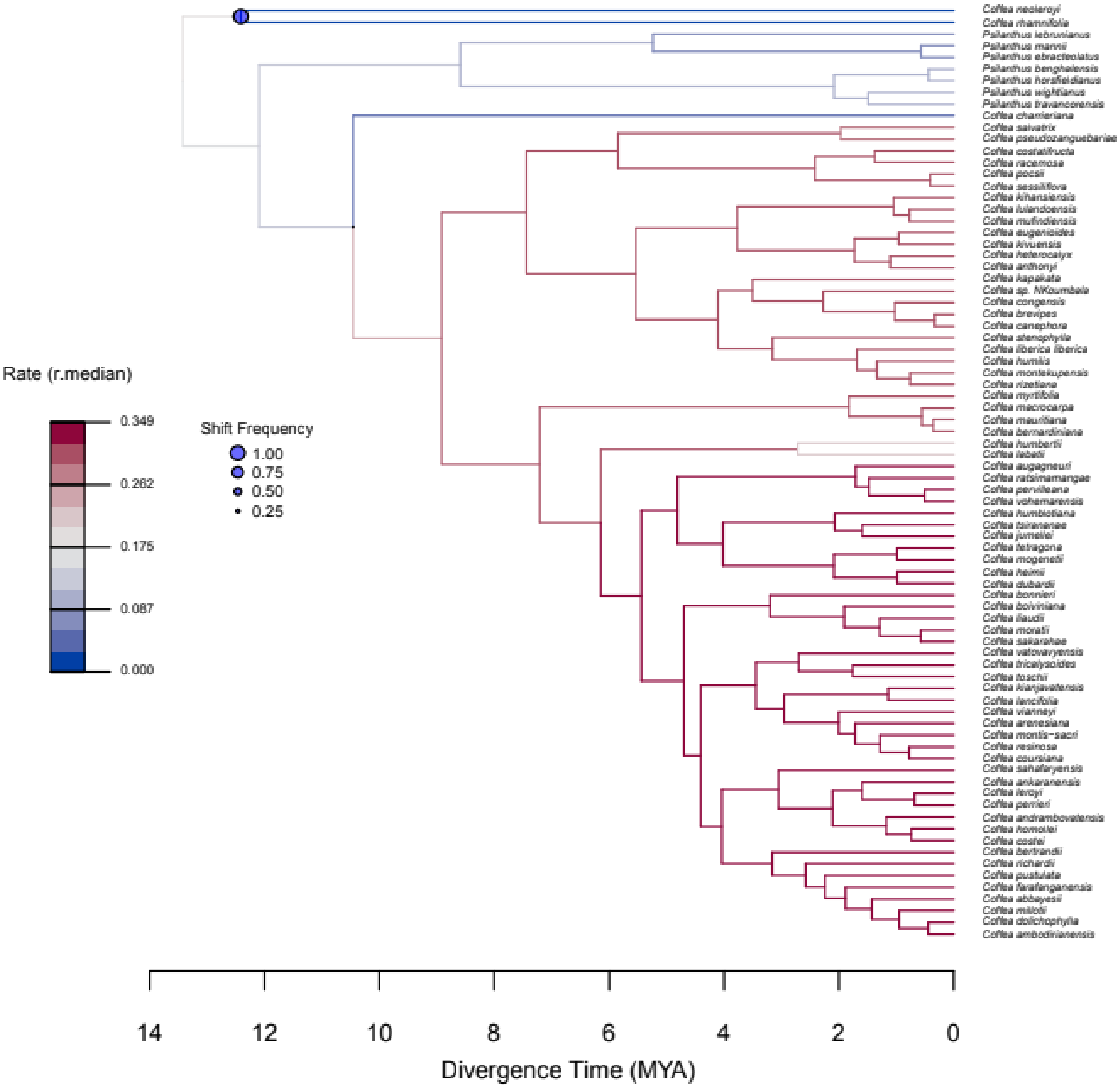


**Fig. S6** Diversification rate shifts retrieved from MEDUSA.

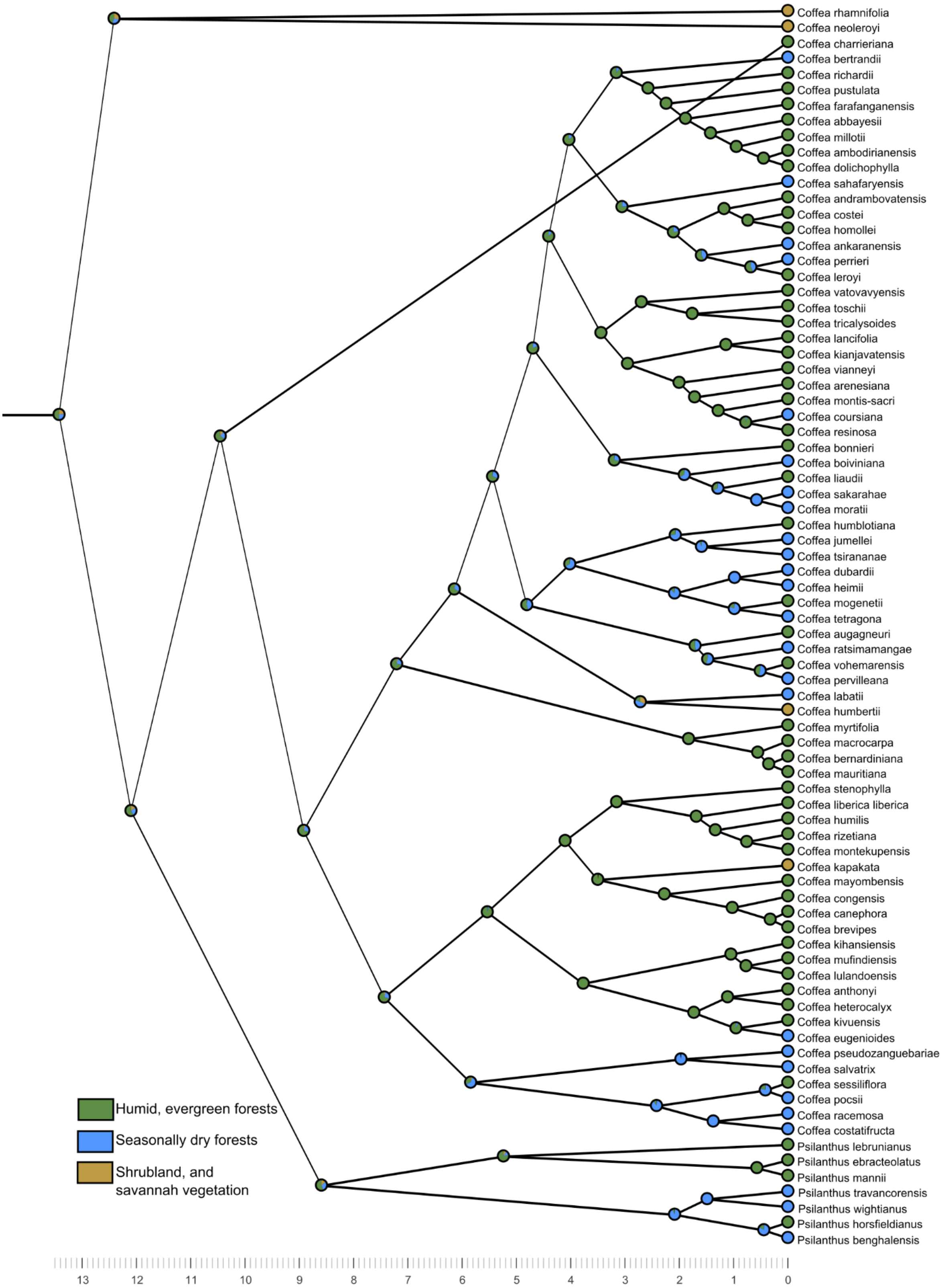


**Fig. S7** Ancestral state reconstruction of the ancestral habitat of Coffea. The states are constructed using maximum likelihood under the Markov k-state one-parameter (MK1) in Mesquite v.4.02 (Maddison and Maddison, 2025).
